# Single-sample estimates of circadian amplitude capture biological variation

**DOI:** 10.64898/2026.12.17.774435

**Authors:** Marc D Ruben, Jiffin K Paulose, Andrew C Liu, John B Hogenesch

## Abstract

Circadian clocks coordinate rhythms in gene expression, metabolism, and immune function, and their disruption is linked to disease. Existing molecular methods can estimate circadian phase from a single sample, answering “What time is the clock?” But they cannot answer another question: “How strongly does it oscillate?” Circadian amplitude, the magnitude of daily gene-expression oscillations, offers a measure of circadian function but typically requires dense time-series sampling, impractical in clinical settings. Here, we develop RADIUS, an algorithm that estimates relative transcriptional amplitude from a single sample, and generates a Circadian Amplitude Score (CAS). RADIUS projects gene expression into a two-dimensional circadian reference space, where angle reflects phase and radial distance provides a proxy for amplitude. Simulations established this relationship and revealed its sensitivity to departures from idealized rhythms. We evaluated CAS across four applications, using dense time series as amplitude benchmarks. In mouse liver, CAS captured amplitude differences across genetic and feeding perturbations, including partial restoration by time-restricted feeding in clock-deficient mice. Without retraining the same healthy-liver reference, CAS detected amplitude reductions following acute and chronic alcohol exposure, although performance varied across disease conditions. CAS also detected age-associated amplitude reductions in mouse adrenal gland and kidney. In human hair follicles, CAS distinguished individuals with high versus low transcriptional amplitude, even with small gene panels, in this small exploratory cohort. Together, these findings demonstrate that RADIUS extracts biologically meaningful information about transcriptional amplitude from single samples and provides a foundation for scalable measures of circadian amplitude in clinical populations.

**Significance Statement:** Circadian clocks coordinate daily physiology, yet evaluating how strongly these clocks drive molecular rhythms remains difficult. Existing methods can estimate circadian timing from a single biological sample, but measuring rhythm amplitude typically requires repeated sampling across the day. We developed RADIUS, a method that uses patterns of gene expression to estimate circadian transcriptional amplitude from one sample. Across experimental studies of feeding, clock disruption, liver disease, and aging, this approach detected amplitude differences in several settings. Exploratory results in human hair follicles suggest the feasibility of small gene panels for future clinical applications. Practical measures of circadian amplitude could help clarify how biological rhythms influence health and evaluate interventions designed to improve it.

## Introduction

Circadian clocks organize physiology around the 24-hour cycle. They coordinate daily rhythms in gene expression, metabolism, immune function, and behavior, aligning internal processes with external light-dark and feeding cycles(1, 2). Circadian disruption is associated with metabolic, immune/inflammatory, and age-related diseases and may contribute to their development or progression(3, 4). These links motivated growing interest in circadian medicine, including interventions that align the timing of nutrition, medications, and light exposure with biological rhythms(5–7).

Translating circadian medicine into clinical practice requires practical measures of circadian function. Most approaches focus on phase, the timing of the circadian cycle. These include dim light melatonin onset, core body temperature rhythms, and molecular gene-expression signatures that can estimate phase from one or a few biological samples(8–14). Actigraphy provides a complementary measure of rest-activity timing, although it does not directly establish endogenous circadian molecular phase.

Single-sample molecular methods are particularly promising because they avoid serial sampling, but their precision, generalizability, and applicability outside controlled settings remain limited(15). Yet phase captures only one dimension of circadian organization. A clock can show the correct time while oscillating weakly. Phase describes *when* rhythms occur; amplitude describes *how strongly* they oscillate. Reduced molecular amplitude has been reported with aging, metabolic dysfunction, and altered feeding schedules(16–18), raising interest in amplitude as a measure of circadian function and health. Without practical measures of amplitude, it remains difficult to determine whether interventions intended to improve circadian function (e.g., timed light exposure, cognitive behavioral therapy, medications, or time-restricted feeding) strengthen molecular rhythms. Here, we focus specifically on transcriptional amplitude, the magnitude of daily oscillations in gene expression. This provides a measurable feature of circadian organization, although it does not, by itself, establish the integrity of the endogenous clock or predict clinical outcomes.

Measuring transcriptional amplitude typically requires repeated sampling across the circadian cycle to capture the rise and fall of gene expression(19). Dense time-series sampling, however, is impractical in many clinical and population settings. This creates a need for methods that estimate transcriptional amplitude from a single biological sample. We reasoned that such an estimate might be possible because coordinated circadian gene expression has a geometric signature. When genes oscillate with different peak times, samples collected across the day trace an orbit in a low-dimensional representation of their expression. Position around the orbit reflects circadian phase, while distance from its center can reflect the magnitude of gene-expression oscillations. Once a reference space is established, an individual sample can be projected into that space, and its radial distance can be used as a proxy for transcriptional amplitude. We term this normalized radial distance the Circadian Amplitude Score (CAS).

Real transcriptomes, however, are more complex. Genes differ in their mean expression, rhythmic amplitude, waveform, and phase distribution. These differences can distort the relationship between radial distance and transcriptional amplitude. Therefore, evaluating CAS requires both i) controlled simulations to establish the conditions under which the geometry is informative and ii) time-series datasets that provide independent benchmarks of rhythm amplitude.

Here, we develop Rhythmic Amplitude Determination In Untimed Samples (RADIUS) and evaluate it across simulations and experimental applications spanning feeding and genetic clock disruption, liver disease, aging, and human hair follicles. Each application follows the same approach: first, establish reference amplitude differences using densely sampled time-series data; second, test whether CAS recovers those differences from individual samples. We evaluate performance across gene-panel sizes and projection methods, including conditions in which the relationship between CAS and time-series amplitude breaks down. Our goal is not to optimize a separate predictor for each biological context, but to determine the extent to which this geometric approach generalizes across tissues, species, and perturbations and to identify its limitations.

## Results

### Simulation: conceptual development of RADIUS and evaluation of CAS

#### Circadian amplitude maps to radial distance in a low-dimensional expression space

First, we simulated hourly expression profiles for 24 circadian genes over a 24-hour period (Methods, Simulation studies). Each gene followed a cosine waveform with identical mesor and amplitude but with peak times evenly distributed across the circadian cycle. We simulated three individuals with identical mesors and peak times but different oscillation amplitudes: a reference individual, one with 50% lower amplitude, and one with 50% higher amplitude (Fig. 1A).

**Fig. 1.**
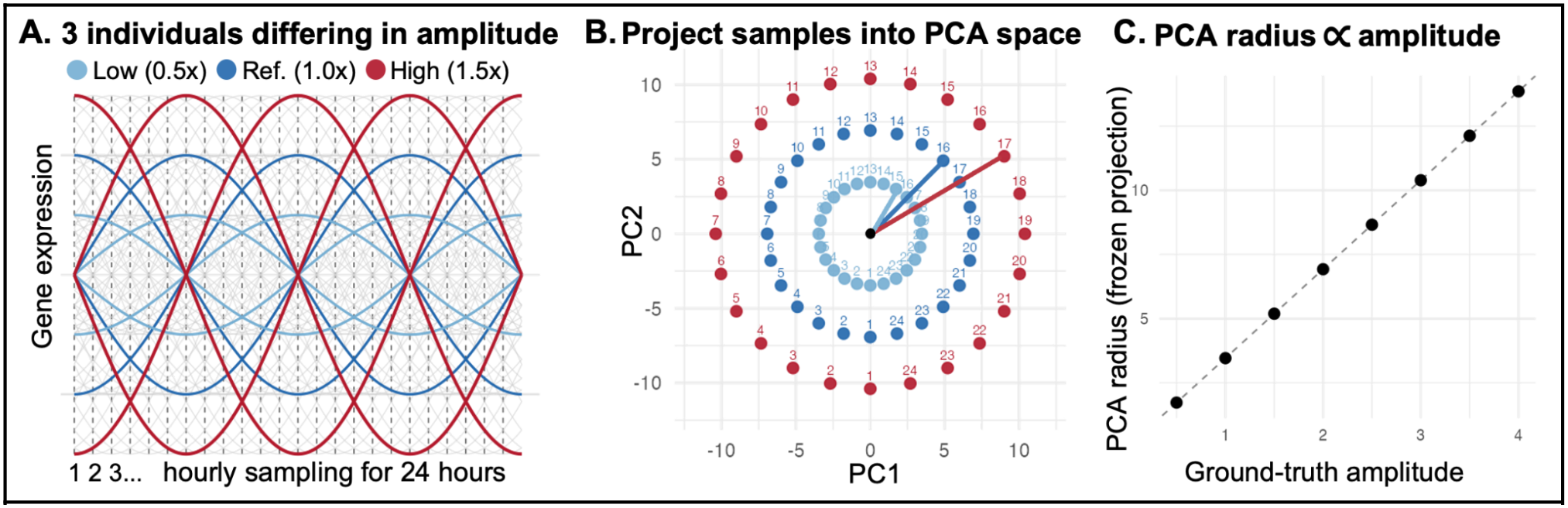
Geometric basis of RADIUS: radial distance scales with simulated transcriptional amplitude. **(A)** Simulated expression of 24 genes over 24 h, with identical mesors and amplitudes but acrophases spaced at 1-h intervals. Three individuals differ only in amplitude: reference (dark blue; 1×), 50% lower (light blue; 0.5×), and 50% higher (red; 1.5×). Four genes with acrophases at 0, 6, 12, and 18 h are highlighted; the remaining genes are gray. **(B)** PCA of the reference individual’s 24 hourly samples, with the other individuals projected into the same PC1–PC2 space without refitting. Points are labeled by sample number. Each individual traces a concentric circular orbit centered at the origin (black dot), progressing in temporal order. **(C)** Radial distance versus simulated amplitude (0.25–2× reference; 0.5–4.0 in increments of 0.5), using the same fixed PCA reference. Radius is constant across each individual’s 24 samples because the simulation is noiseless. Dashed line indicates a linear fit through the origin (slope = 3.46; R² = 1.00). PC, principal component.

We used principal component analysis (PCA) to project the reference individual’s 24-dimensional expression profiles into a two-dimensional space, then projected the other two individuals into this same space without refitting the model. The resulting trajectories formed concentric circular orbits (Fig. 1B). Samples progressed around each orbit in temporal order, with angular position corresponding to circadian phase. Individuals with lower or higher transcriptional amplitudes traced smaller or larger orbits, respectively. Across simulated amplitudes ranging from 0.25 to 2 times the reference, orbit radius scaled linearly with transcriptional amplitude (Fig. 1C).

These results establish the geometric basis for estimating circadian amplitude from a single biological sample. Once a reference space is defined, an individual expression profile can be projected into that space, and its radial distance used as a proxy for transcriptional amplitude. We define the Circadian Amplitude Score (CAS) as this distance normalized to the mean radius of the reference samples. A CAS of 1 corresponds to the mean reference radius, while values below or above 1 indicate smaller or larger radial distances, respectively. New samples are projected into the fixed reference space without refitting, allowing amplitude-related differences to be assessed from individual samples.

#### Real transcriptomes depart from the idealized case

The initial simulations assumed sinusoidal gene-expression rhythms with identical mesors and amplitudes and peak times distributed evenly across the circadian cycle. Real circadian transcriptomes are more heterogeneous, and their rhythms rarely follow ideal sinusoids. In the densely sampled Hughes dataset (20) (hourly sampling over 48 hours from mouse liver), rhythmic genes varied widely in mean expression, amplitude, and waveform, and their peak times were unevenly distributed across the day (Fig. 2A). Thus, although the idealized simulations establish the geometric rationale for CAS, they do not capture the complexity of real circadian gene expression.

**Fig. 2.**
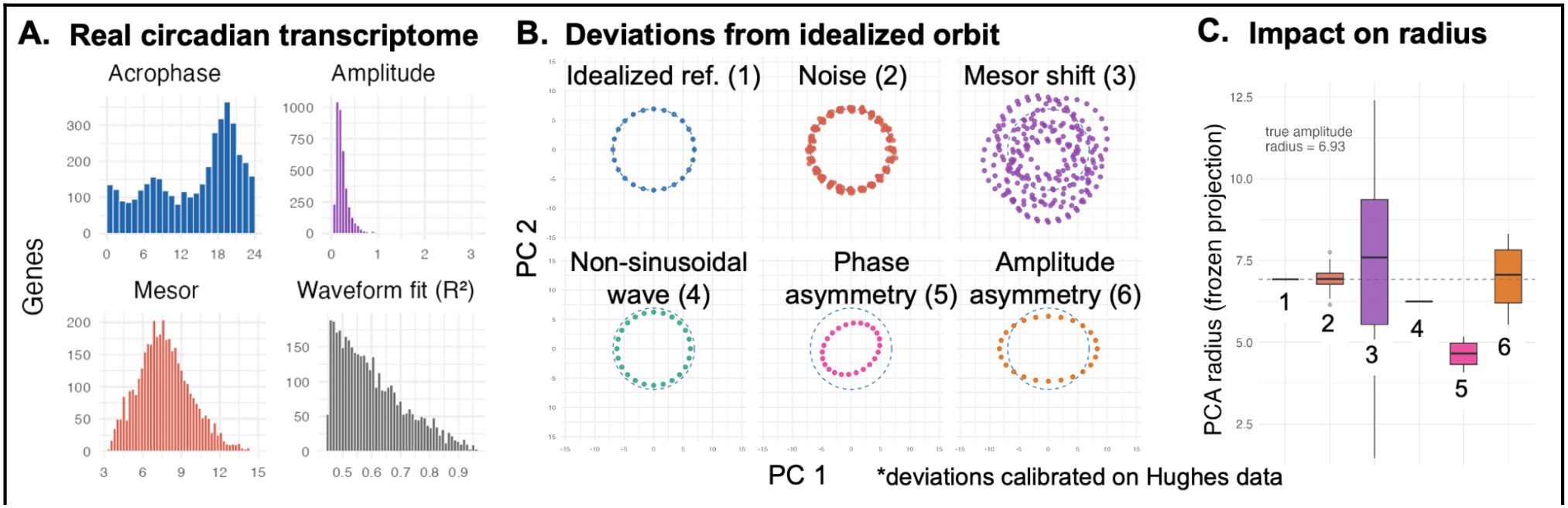
Sensitivity of radial distance to departures from idealized circadian rhythmicity. **(A)** Distributions of cosinor-fitted acrophase (1-h bins), amplitude, mesor (log2 expression), and goodness of fit (R²) for 3,890 rhythmic genes in Hughes mouse liver (FDR < 0.01; 50 bins for amplitude, mesor, and R²). **(B)** PC1–PC2 orbits for the idealized reference (1) and the most severe level of five independently simulated departures: added noise (2; SD 0.25; 12 replicates/h), mesor heterogeneity (3; SD 3.5; 10 panels), non-sinusoidal waveform (4; k = 0.9), uneven acrophase distribution (5; von Mises κ = 1.5, centered at ZT6), and amplitude–acrophase coupling (6; α = 0.4). All samples were projected into the fixed PCA reference from Fig. 1 without refitting. Dashed circle, reference orbit (radius 6.93). **(C)** Radial-distance distributions for the conditions in (B), numbered accordingly. Dashed line, reference radius. Boxes indicate medians and interquartile ranges; whiskers extend to 1.5 × IQR. Each box includes 288 samples for noise (24 h × 12 replicates), 240 for mesor heterogeneity (24 × 10 panels), and 24 for each remaining departure. The latter have no replicates; their spread reflects orbit distortion rather than sampling noise.

#### Departures from idealized rhythmicity introduce distinct sources of bias and variability

To examine the sensitivity of radial distance to this heterogeneity, we independently introduced five departures into the idealized simulations: measurement noise, gene-specific shifts in mesor, non-sinusoidal waveforms, uneven phase distributions, and associations between gene amplitude and phase (Fig. 2B, Methods, Simulation studies). Wherever possible, perturbation magnitudes were informed by the Hughes data. Mean gene-level rhythmic amplitude was held constant, allowing us to assess how each departure affected radial distance without changing the mean simulated amplitude.

The departures produced markedly different effects (Fig. 2B-C, Data file S1-2). Added noise primarily increased variability in radial distance. Differences in gene mesor produced substantially greater variability, reaching ∼40% of the reference radius at the most extreme level, together with modest positive bias. Non-sinusoidal waveforms systematically reduced estimated radius by up to 10%, whereas uneven phase distributions produced the largest negative bias, reaching ∼33% under severe phase clustering. Importantly, these effects were not interchangeable: some departures shifted the average radius, whereas others primarily increased the dispersion of individual-sample estimates.

These simulations show that radial distance is sensitive not only to amplitude but also to other features of rhythmic gene expression. Systematic bias can alter the apparent amplitude of an entire condition, whereas greater variability reduces the reliability of individual-sample estimates, even when the group mean remains accurate. Next, we evaluated CAS in experimental datasets, comparing reference-building methods and gene-panel sizes across diverse biological conditions.

### Time-restricted feeding

#### Time-series analysis establishes a consistent ordering of circadian amplitude across genotype and feeding conditions

We first established a time-series benchmark for evaluating CAS using mouse liver transcriptomic datasets examining the effects of feeding schedules and genetic disruption of the circadian clock. We assembled eight experiments from three publications, spanning ad libitum (AL) and time-restricted feeding (TRF), wild-type and Cry1/Cry2 double-knockout (CDKO) mice, and differences in diet, lighting conditions, and expression profiling platforms (20–22) (Fig. 3A). The Hughes dataset, comprising hourly sampling over 48 hours in wild-type mouse liver, served as the reference. We identified ∼3,900 rhythmic genes in this dataset (FDR < 0.01; Methods, Ground-truth transcriptional amplitude).

**Fig. 3.**
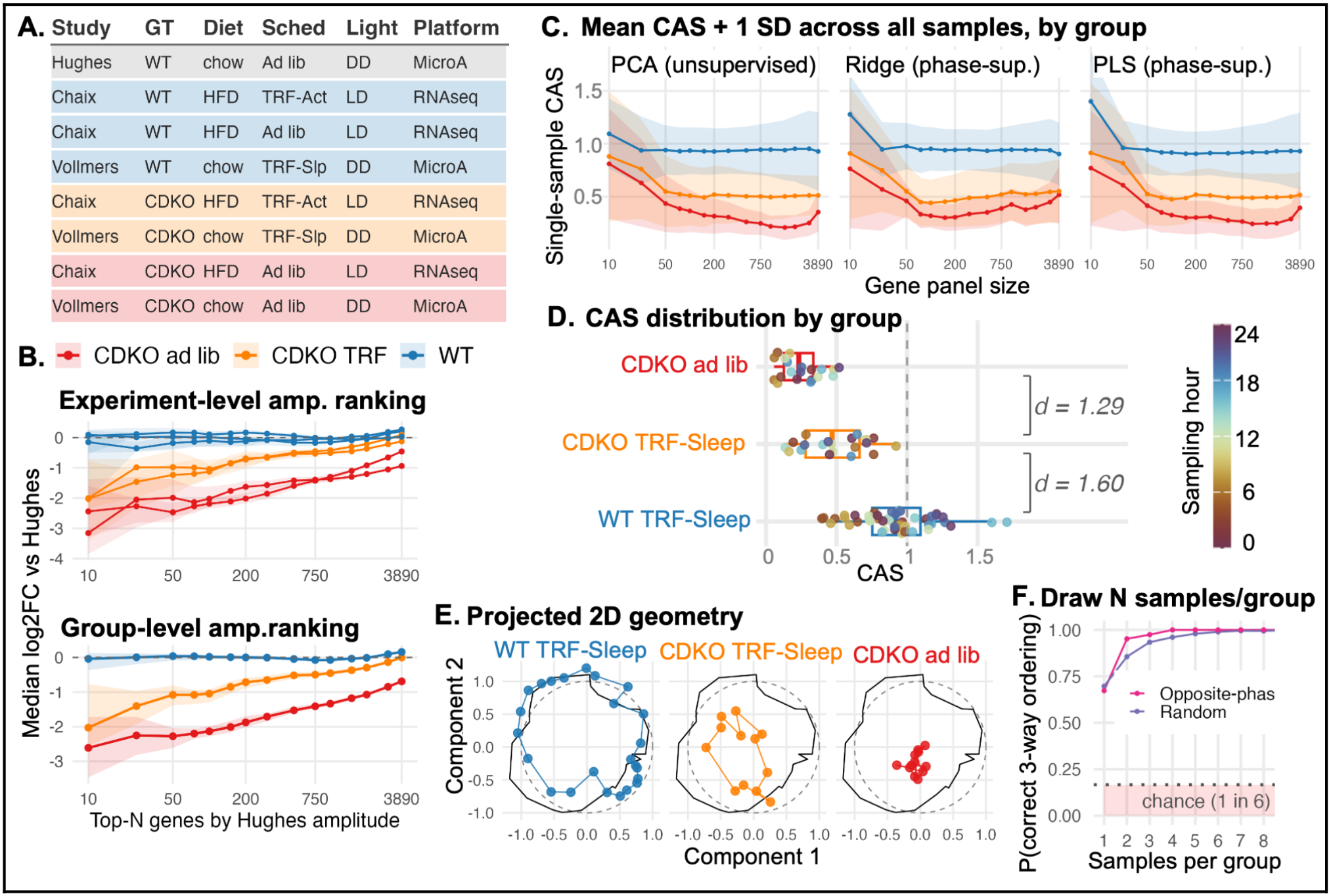
Mouse liver transcriptional amplitude across feeding schedules and genetic clock disruption. **(A)** Eight experiments grouped as wild type (WT; blue), Cry1/Cry2 double knockout (CDKO) with time-restricted feeding (TRF; orange), and CDKO ad libitum (red). Hughes (gray) served as the reference and was excluded from these groups. Columns indicate study, genotype (GT), diet (chow or high-fat diet, HFD), feeding schedule (Ad lib, ad libitum; TRF-Slp, sleep-phase TRF; TRF-Act, active-phase TRF), lighting (DD, constant darkness; LD, light–dark cycle), and expression platform (MicroA, Affymetrix microarray; RNAseq, RNA sequencing). Sampling intervals and sample sizes were: Hughes, 1 h (n = 48; averaged to 24 time points); Vollmers WT, 1 h (n = 24); Vollmers CDKO, 2 h (n = 12 each); Chaix WT, 4 h (n = 11–12); and Chaix CDKO, 3 h (n = 8 each). **(B)** Median log2 amplitude ratio relative to Hughes across 15 gene-panel sizes (10–3,890 genes; log scale), ranked by Hughes amplitude among rhythmic genes (FDR < 0.01). Amplitudes were estimated by 24-h cosinor and floored at 0.01 before calculating ratios. Top, individual experiments; bottom, experiments pooled by group. Dashed line, equal amplitude to Hughes; ribbons, gene-bootstrap 95% confidence intervals (500 resamples per experiment; 1,000 per group). Chaix panels contained up to 3,555 genes because 335 reference genes were absent from their annotation. **(C)** Mean CAS ± SD across held-out samples (CDKO ad libitum, n = 20; CDKO with TRF, n = 20; WT, n = 47; studies pooled) by gene-panel size and projection method (PCA, ridge, PLS), using Hughes-trained references. Colors as in (B). **(D)** Individual CAS distributions for PLS with 1,500 genes, with points colored by sampling hour. Dashed line, CAS = 1. **(E)** PLS projections of Vollmers WT TRF-Slp, CDKO TRF-Slp, and CDKO ad libitum samples, connected in sampling-time order to form closed trajectories. Black loop, Hughes reference trajectory; dashed circle, unit-circle cosine–sine target. **(F)** Probability of correct three-group ordering by number of samples per group (PLS, 1,500 genes). Group means were calculated from k samples selected randomly with replacement (Random) or at evenly spaced model-predicted phases from a random starting phase (Opposite-phase). Estimates used 2,000 draws per point for k > 1 and exact enumeration for k = 1. Shaded band, chance probability (1/6).

For each of the seven experiments, we calculated the 24-hour rhythmic amplitudes of individual genes from the full time series and expressed them relative to the corresponding genes in the Hughes reference dataset (Data file S3). We summarized these differences across panels ranging from 10 to the full 3,890 rhythmic genes (Fig. 3B; Data file S4). Despite substantial experimental heterogeneity, three biological groups showed a consistent amplitude ordering. CDKO mice fed ad libitum had the weakest transcriptional rhythms, CDKO mice receiving TRF had intermediate amplitudes, and wild-type mice had the strongest rhythms, with relatively little difference between feeding schedules. This ordering held across all 15 gene-panel sizes tested, although smaller panels produced wider confidence intervals around the amplitude estimates (Fig. 3B; Data file S4).

At 1,500 genes, median log2 amplitude ratios relative to Hughes were −1.18 for CDKO ad libitum (95% CI, −1.23 to −1.13), −0.37 for CDKO with TRF (−0.42 to −0.32), and −0.03 for wild type (−0.07 to 0.00) (Data file S4). Thus, TRF was associated with partial restoration of transcriptional amplitude in CDKO mice, whether feeding was restricted to the normal active or rest phase. Although gene-level responses varied across experiments (Data file S3), these results established a consistent time-series amplitude benchmark for evaluating CAS.

#### Single-sample CAS recovers the time-series amplitude ordering across conditions

We next constructed a two-dimensional reference space using the Hughes samples and projected each of the held-out samples from the seven remaining experiments (n = 87) into that fixed space. We compared three projection methods: unsupervised principal component analysis (PCA) and two phase-supervised approaches, circular partial least squares (cPLS) and ridge regression (fig. S1A; Methods, RADIUS algorithm and Circadian Amplitude Score). For each method, CAS was calculated as the projected sample’s radial distance normalized to the mean reference radius.

Across all three methods and 15 gene-panel sizes, mean CAS reproduced the time-series amplitude ordering: wild type highest, CDKO with TRF intermediate, and CDKO ad libitum lowest (Fig. 3C, Data file S5). Although separation was less consistent with very small panels, the ordering stabilized as panel size increased. With cPLS and a 1,500-gene panel, mean CAS values were 0.93, 0.50, and 0.25 for wild type, CDKO with TRF, and CDKO ad libitum, respectively. All three projection methods performed similarly at the group level, with separation even among smaller gene panels (Fig. 3C, Data file S5).

#### Single-sample discrimination depends on gene-panel size and projection method

Because group-average separation does not establish reliability for individual samples, we next assessed how often CAS correctly ordered one sample from each of the three biological groups, evaluating all possible three-sample combinations (Fig. S1B; Methods, Evaluation of CAS).

Performance improved with increasing gene number, reaching a plateau at approximately 1,000–2,000 genes for PCA and cPLS before declining with the full rhythmic gene set. Ridge regression performed best with smaller panels (100–150 genes), with declining performance at larger sizes (Fig. S1B; Data file S6).

At 1,500 genes, CAS recovered the correct three-way ordering in 79% of sample combinations using PCA, 69% using cPLS, and 56% using ridge regression, compared with 17% expected by chance.

Thus, although the methods produced similar group means, they differed substantially in their ability to distinguish individual samples. We selected cPLS with 1,500 genes as a working configuration for subsequent analyses, based on the precision of the time-series amplitude benchmark (Fig. 3B), consistent separation of group-average CAS values (Fig. 3C), and the maximum of the smoothed PCA/cPLS single sample ordering curve (Fig. S1B; Data file S6). Although considerably smaller gene panels also showed promising performance, we prioritized a configuration with stable amplitude separation for further characterization of RADIUS geometry and evaluation across biological contexts.

#### Individual CAS distributions and projected orbits reflect transcriptional amplitude differences

We next examined the distributions of individual CAS values across three conditions from Vollmers et al.: CDKO ad libitum, CDKO with sleep-phase TRF, and wild type with sleep-phase TRF (Fig. 3A). We focused on these experiments to assess CAS discrimination under more comparable experimental conditions, with consistent lighting, diet, and gene-expression profiling platforms. We quantified group separation using Cohen’s d, which expresses the difference between group means relative to their pooled standard deviation (23). Using cPLS with 1,500 genes, Cohen’s d was 1.27 for CDKO with TRF versus CDKO ad libitum and 1.58 for wild type versus CDKO with TRF, indicating large standardized differences between groups (Fig. 3D). Despite these substantial differences, the distributions overlapped, consistent with imperfect single-sample discrimination.

This separation was also evident in the underlying geometry of the projected samples (Fig. 3E). In the 1,500-gene cPLS reference space, wild-type samples traced the largest orbit, approximating the Hughes reference trajectory. CDKO mice fed ad libitum clustered closest to the center, while TRF increased the projected orbit size in CDKO mice, producing a more organized trajectory that remained smaller than in wild type. Thus, progressively weaker transcriptional amplitudes established from the full time-series data corresponded to progressively smaller projected orbits, reproducing the geometric relationship predicted by simulation.

#### Additional samples improve the reliability of amplitude discrimination

We next returned to the full set of seven held-out experiments to examine whether additional sampling improved CAS discrimination. Building on the single-sample ordering analysis (Fig. S1B), we evaluated how averaging CAS across increasing numbers of samples per group affected the probability of recovering the correct three-way ordering (Fig. 3F). We also tested whether selecting samples distributed across known collection times improved performance compared with random sampling.

Using cPLS with 1,500 genes, the probability of correct ordering increased from 69% with one sample per group to 85% with two randomly selected samples per group. Selecting two samples at different circadian phases increased this probability further to 97% (Fig. 3F; Data file S7).

Together, these results demonstrate that a RADIUS reference trained exclusively on healthy mouse liver can recover group-level transcriptional amplitude differences associated with genetic clock disruption and feeding schedules using scores derived from individual samples. Although performance depends on gene-panel composition and projection method, even a few additional samples substantially improve reliability. We next examined whether the same fixed reference could detect amplitude changes associated with liver disease.

### Liver Disease

#### Time-series analysis reveals reduced circadian amplitude across distinct models of liver pathology

We next examined transcriptional amplitude in three published mouse models of liver pathology: acute ethanol exposure, chronic ethanol feeding, and a choline-deficient, high-fat diet (cdHFD)(24, 25). Together, these provided four disease-control contrasts, including separate analyses of female and male mice in the diet-induced model (fig. S2A).

Using the same time-series approach established in the feeding analysis, we estimated 24-hour amplitudes for the Hughes rhythmic gene panel and compared each disease condition with its corresponding experimental control (Methods, Ground-truth transcriptional amplitude; Data file S8). All four contrasts showed reduced transcriptional amplitude across all tested gene-panel sizes (estimates were negative at every panel size, with confidence intervals excluding zero at 14 of 15 sizes, and at all 15 for chronic alcohol) (Fig. 4A; Data file S9). At 1,500 genes, median log2 amplitude ratios were −0.15 for acute alcohol exposure (95% CI, −0.24 to −0.09), −0.38 for chronic alcohol (−0.45 to −0.31), −0.36 for cdHFD females (−0.42 to −0.31), and −0.40 for cdHFD males (−0.48 to −0.32) (Data file S9). Thus, transcriptional amplitude was broadly reduced across both alcohol-associated and diet-induced liver pathology, with a larger reduction under chronic than acute alcohol exposure.

**Fig. 4.**
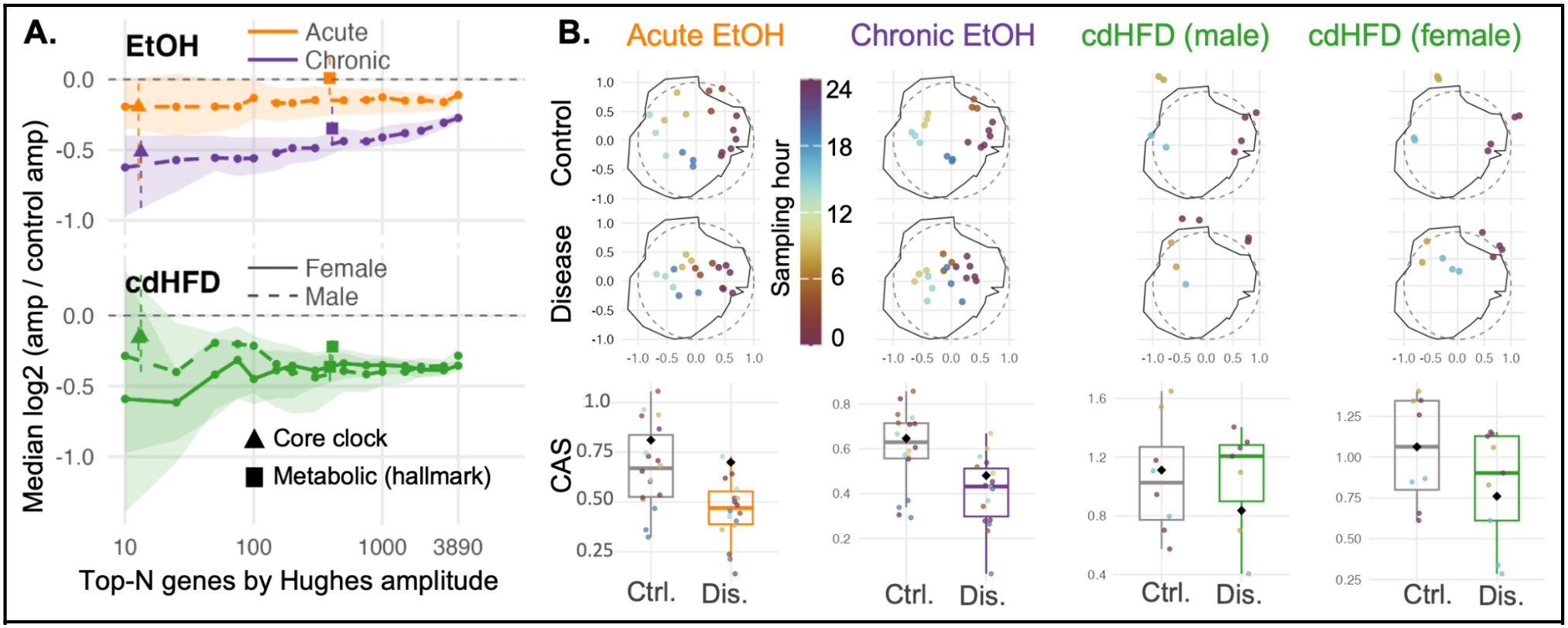
Transfer of a frozen RADIUS reference to mouse models of liver disease: CAS detects alcohol-associated but not diet-induced amplitude loss. **(A)** Median log2 ratio of fitted amplitude between disease and matched control (y-axis) as a function of gene-panel size (x-axis; top N genes by Hughes amplitude within the rhythmic pool, log scale) for acute ethanol (orange), chronic ethanol (purple), and cdHFD (green; solid, female; dashed, male). Ribbons show 95% bootstrap confidence intervals across genes (1,000 resamples); the dashed horizontal line marks no change. Triangles and squares show the median log2 ratio and 95% confidence interval for core clock genes (13 genes) and metabolic genes (398–400 genes), respectively, plotted at their panel size. **(B)** Control and disease samples projected into the fixed Hughes-trained PLS reference space (1,500 genes; no refitting). Top, projections (Comp. 1, Comp. 2) of individual samples, colored by sampling time; the black loop is the Hughes reference trajectory and the dashed circle is the unit-circle cosine–sine target. Bottom, single-sample CAS for control (gray) and disease samples (colored); black diamond marks the time-series median amplitude of each arm relative to Hughes (1,500 genes). Sample sizes (control/disease): acute and chronic ethanol, 18/18; cdHFD female, 8/7; cdHFD male, 8/9.

We also examined whether two functionally defined gene subsets reflected the broader transcriptomic response: core clock genes and metabolic genes. Core clock genes generally showed reduced amplitude following alcohol exposure but responded less consistently in the cdHFD model (Fig. 4A; Data file S9). In cdHFD females, the median amplitude reduction was smaller for core clock genes than for the full rhythmic panel (−0.16 versus −0.36). In males, the core clock estimate was imprecise and unchanged (−0.15; 95% CI, −0.40 to 0.31). Several individual core clock genes maintained or increased their amplitude despite the broader reduction in rhythmic gene expression (Data file S8). In contrast, metabolic genes followed the broader response in chronic alcohol and cdHFD females, less so in cdHFD males, and showed no change under acute alcohol (Fig. 4A, Data file S9). These findings indicate that attenuation of the rhythmic transcriptome does not necessarily reflect comparable weakening of core clock gene rhythms.

#### A fixed RADIUS reference detects alcohol-associated amplitude loss but not consistently diet-induced amplitude loss

We next applied the same 1,500-gene cPLS reference model used in the feeding analysis, trained exclusively on healthy Hughes liver samples. No genes, model parameters, or reference representations were adjusted for the disease datasets. Individual samples from each disease and control condition were projected into this fixed space, and CAS differences were evaluated within each matched contrast (Fig. 4B; Data file S10; Methods, Evaluation of CAS).

CAS recovered the direction of amplitude reduction in both alcohol models. The log2 ratio of median CAS between disease and control was −0.56 for acute alcohol exposure (95% CI, −0.91 to −0.15) and −0.53 for chronic exposure (−1.14 to −0.28). Consistent with these differences, alcohol-exposed samples projected closer to the reference center, producing smaller orbits (Fig. 4B; Data file S10). However, CAS did not reproduce the greater reduction observed with chronic compared with acute alcohol exposure in the time-series analysis. Thus, the fixed reference recovered the direction, but not the relative magnitude, of alcohol-associated amplitude changes.

The diet-induced model yielded a different result. Despite reduced amplitude in the full time-series analysis, CAS did not consistently distinguish cdHFD mice from their controls (Fig. 4B; Data file S10). In males, the estimated CAS difference was positive (log2 ratio +0.25; 95% CI, −0.82 to 0.75), opposite the time-series result. In females, the estimate was negative (−0.22) but highly uncertain (−1.42 to 0.46).

The projected geometry offered a possible explanation for this discrepancy. Rather than contracting toward the reference center, cdHFD samples showed displacement within the two-dimensional space. Because CAS measures radial distance, shifts in projected position can obscure an underlying reduction in rhythmic amplitude. This behavior is consistent with the geometric vulnerabilities identified in our simulations, although the mechanisms causing the displacement remain unresolved. Sparse temporal sampling and cross-study differences in experimental conditions or expression profiling may also contribute.

Together, these results highlight both the potential and limitations of transferring a fixed RADIUS reference across biological contexts. The Hughes-trained model detected amplitude weakening following acute and chronic alcohol exposure but did not consistently recover the reductions associated with diet-induced liver pathology. Thus, reductions in time-series-derived transcriptional amplitude do not necessarily translate into smaller radial distances, particularly when disease alters other features of gene expression.

### Aging

#### Time-series analysis reveals age-associated amplitude reductions across multiple tissues

Next, we examined whether CAS could detect age-related changes in circadian amplitude and whether the approach could extend beyond the liver. We analyzed published transcriptomic time series from young (6-month-old) and aged (18-month-old) mice across six tissues: heart, adrenal gland, kidney, lung, hypothalamus, and skeletal muscle. Samples were collected at 4-hour intervals over two days, yielding 12 time points per tissue and age group(16) (fig S2B).

Because rhythmic gene expression differs across tissues, we established a separate time-series amplitude benchmark for each tissue. We identified rhythmic genes in young animals and compared their fitted 24-hour amplitudes with those of the same genes in aged animals, evaluating panels ranging from 10 to 3,000 genes (Methods, Ground-truth transcriptional amplitude; Data file S11). All six tissues showed reduced transcriptional amplitude with age, consistently across panel sizes (Fig. 5A; Data file S12; fig S2C). At 1,500 genes, median log2 amplitude ratios (aged versus young) ranged from −1.06 in adrenal gland to −0.32 in kidney, with intermediate reductions in heart, hypothalamus, skeletal muscle, and lung (Data file S12). Thus, aging was associated with broadly weaker transcriptional rhythms, although the magnitude varied among tissues. These estimates are conditional on gene sets selected from young animals, which may exaggerate the apparent age-related decline.

**Fig. 5.**
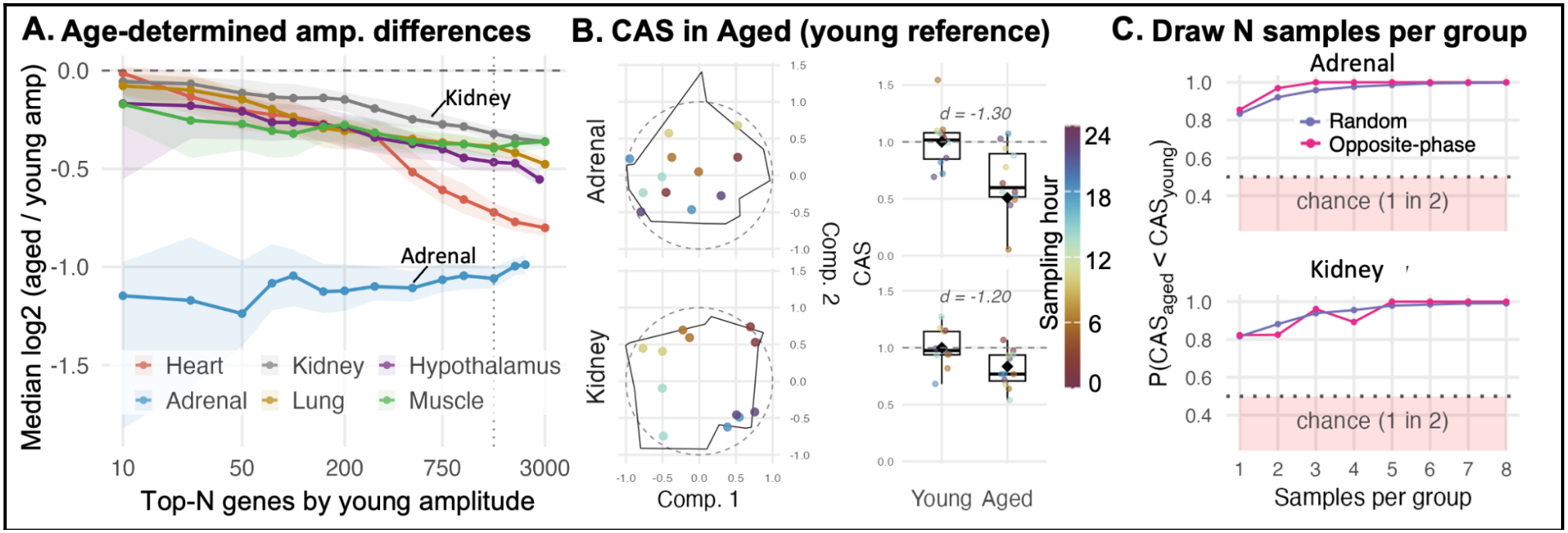
Age-associated loss of transcriptional amplitude across mouse tissues and its recovery by tissue-specific RADIUS references. **(A)** Median log2 ratio of fitted 24-h amplitude (aged, 18 months, relative to young, 6 months) as a function of gene-panel size. Ribbons show gene-bootstrap 95% confidence intervals (1,000 resamples); the dashed line marks no change and the dotted line marks 1,500 genes. Curves end at a tissue’s pool size when it is below 3,000 (adrenal, 2,296; hypothalamus, 2,783). **(B)** Adrenal gland and kidney samples projected into tissue-specific PLS reference spaces (1,500 genes; fitted to young samples only; no refitting). Left, projections (Comp. 1, Comp. 2) of aged samples, colored by sampling hour; the black loop is the young reference trajectory and the dashed circle is the unit-circle cosine–sine target. Right, CAS of young (in-sample) and aged samples (12 per group, one per time point). Black diamonds mark the time-series median amplitude relative to young (1,500 genes), the dashed line marks CAS = 1, and d is Cohen’s d (aged versus young). **(C)** Probability that mean CAS was lower in aged than in young samples as a function of samples per group, using samples drawn randomly with replacement (Random) or chosen at evenly spaced model-predicted phases from a random starting phase (Opposite-phase). Estimates used 2,000 draws per point for k > 1 and exact enumeration for k = 1. The shaded band marks chance (1 in 2).

#### Tissue-specific RADIUS references recover age-associated amplitude reductions

We next focused on adrenal gland and kidney, representing the largest and smallest time-series amplitude reductions, respectively. Unlike the preceding applications, which used a fixed Hughes liver reference, we constructed separate reference spaces from young animals in each tissue, using the 1,500 highest-amplitude genes (Methods, Evaluation of CAS). These references were then held fixed while aged samples were projected into them.

The resulting geometry broadly reflected the time-series findings (Fig. 5B; Data file S13). In kidney, where aging produced a relatively modest reduction in rhythmic amplitude, aged samples traced a slightly contracted orbit relative to the young reference. In adrenal gland, the contraction was more pronounced and accompanied by substantial disruption of the temporal trajectory: aged samples no longer progressed around the reference orbit in the expected phase order.

CAS values were lower in aged animals in both tissues (Fig. 5B; Data file S13). The log2 ratio of median CAS (aged versus young) was −0.77 in adrenal gland (95% CI, −1.02 to −0.11) and −0.34 in kidney (−0.58 to −0.03). These estimates were directionally consistent with the time-series benchmarks, although the magnitude of the CAS reduction was smaller than the corresponding time-series reduction in adrenal gland. Although the reduction in CAS was greater in adrenal gland than in kidney, the standardized effect sizes were similar between tissues (Cohen’s d = −1.3 in adrenal gland and −1.2 in kidney) (Fig. 5B), reflecting the substantially greater differences in the magnitude of CAS changes relative to within-group variability. This difference may reflect the clear disorganization of the adrenal trajectory, which increased variation in radial distance among aged samples.

#### Additional samples improve amplitude discrimination

We next evaluated the probability that CAS would correctly rank randomly selected young and aged samples, with 50% expected by chance (Fig. 5C; Data file S14). Using one sample from each age group, CAS was higher for the young sample in 83% of draws in adrenal gland and 82% in kidney. Performance increased to 92% and 90%, respectively, with two samples per group, and to 96% and 94% with three samples. Selecting samples distributed across circadian phase provided an additional advantage in adrenal gland, increasing correct ordering to 98% with two samples and 100% with three. The benefit was less consistent in kidney, suggesting that phase-spaced sampling may not improve discrimination uniformly across tissues.

Together, these findings extend the RADIUS approach beyond liver and demonstrate its ability to recover age-associated amplitude differences using tissue-specific references. Although the young samples served both to construct the reference and as the comparison group, the results provide encouraging evidence that this geometric approach can be applied across distinct tissues.

### Natural human variation

#### Time-series analysis identifies individuals with consistently high and low transcriptional amplitude

We examined whether CAS could detect natural variation in circadian amplitude in humans. We analyzed a published dataset of 13 healthy participants who self-collected hair follicles approximately every three hours over 33 hours while maintaining their usual daily activities(15). Gene expression was measured using a targeted 73-gene circadian panel, yielding 145 analyzable samples. Unlike the preceding applications, this study included no experimental perturbation or predefined groups expected to differ in amplitude.

We first estimated gene-level rhythmic amplitudes from each participant’s full time series and standardized them relative to the other participants. To assess the robustness of between-person differences, we ranked participants across 18 gene-panel definitions spanning different panel sizes and biologically curated gene sets (Methods, Ground-truth transcriptional amplitude). The observed between-participant variation exceeded that expected under permutation of participant labels (2,000 permutations; p < 0.0005), although the proportion of amplitude variation attributable to participants was modest (intraclass correlation = 0.11) (fig. S3A; Data file S16).

Participants differed in the stability of their rankings (Fig. 6A; Data file S15). Two participants (M7 and O7) consistently ranked among those with the highest transcriptional amplitudes, while two others (R3 and Z7) consistently ranked near the bottom. The remaining nine participants varied substantially in rank depending on gene-panel composition. Thus, although the data did not support a reliable ordering of all 13 individuals, they identified a small set of stable high- and low-amplitude phenotypes. We used these extremes as the time-series-derived benchmark for evaluating CAS.

**Fig. 6.**
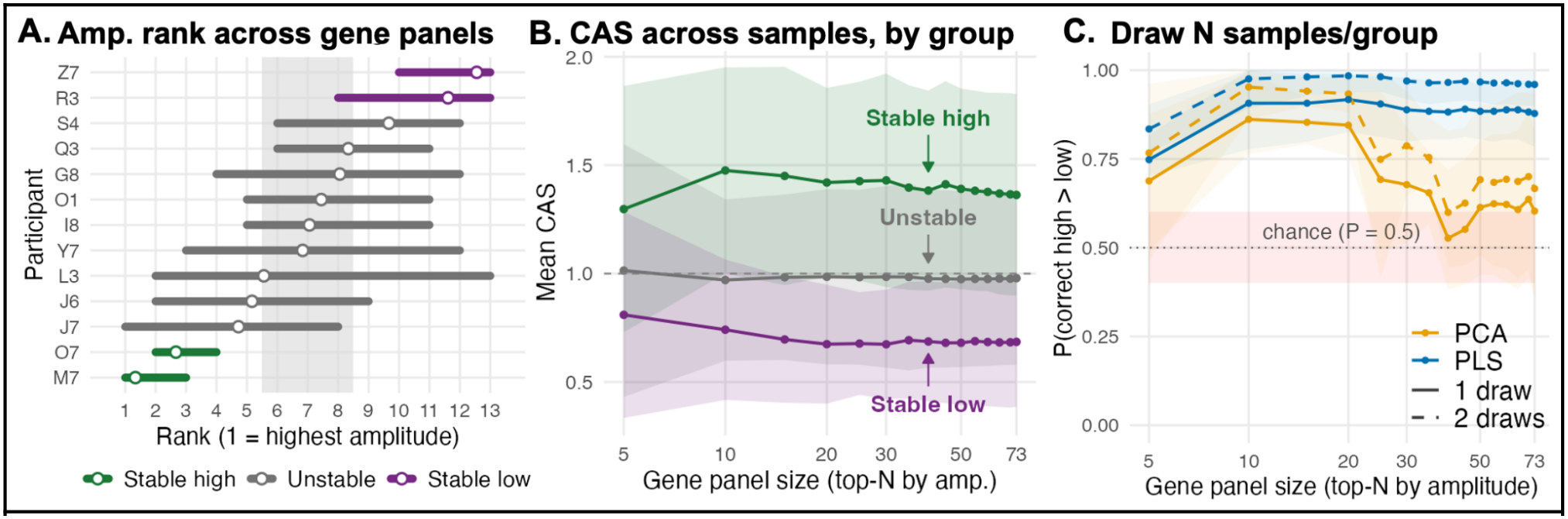
Human hair-follicle amplitude benchmark and single-sample CAS in 13 healthy participants. **(A)** Rank of each participant’s transcriptional amplitude (1 = highest) across 18 gene-panel definitions: 15 nested top-N panels (5–73 genes) and three fixed panels (core clock, 17-gene final set from Maier et al., full 73-gene panel). Amplitude is the median of standardized gene-level cosinor amplitudes. Gene ranking and standardization for each participant used only the other 12 participants. Segments span the minimum to maximum rank, open circles mark the mean rank, and the grey band marks the middle third of ranks. Colors show stability class: stable high (green; M7, O7), stable low (purple; R3, Z7), and unstable (grey; remaining nine participants). Classes were assigned by the outer-third criterion in Methods (at least 16 of 18 panels, never in the opposite outer third). **(B)** Mean CAS ± SD across all held-out samples in each stability class, by gene-panel size (top-N by amplitude; log scale). CAS used phase-supervised PLS with leave-one-participant-out (LOPO) references: each participant was projected into a reference fitted on the other 12 participants, using a participant-specific gene panel. Dashed line, CAS = 1, the mean reference radius (the average of the other 12 participants, not a healthy reference). **(C)** Probability that CAS from a randomly selected stable-high sample exceeds CAS from a randomly selected stable-low sample (P(correct high > low)), by gene-panel size, for PCA (orange) and PLS (blue). Solid lines show one sample per group (equivalent to AUROC). Dashed lines show the mean of two distinct samples per group, enumerated exactly. Ties count as 0.5. Ribbons show 95% participant-level bootstrap intervals (2,000 resamples of the two stable-high and two stable-low participants). The red band marks a nominal chance zone (0.4–0.6) around P = 0.5 (dotted line). Stable-high and stable-low groups were defined from the same cohort in which CAS was evaluated, and each contains only two participants, so estimates are exploratory.

#### Leave-one-participant-out CAS distinguishes high- and low-amplitude participants

Because no independent reference cohort was available, we used a leave-one-participant-out approach. For each participant, we constructed a reference space using the other 12 participants and projected the held-out participant’s samples into it (Methods, Evaluation of CAS). This ensured that each participant was evaluated using a model fitted without their own expression profiles. We compared PCA and phase-supervised cPLS across gene-panel sizes, normalizing each projected radius to the mean radius of its corresponding reference.

A clinically implementable test should use as few genes as possible. The 1,500-gene panels used in the earlier mouse analyses may offer little cost or workflow advantage over whole-transcriptome profiling. In the human hair analysis, mean CAS generally followed the expected ordering: stable-high participants scored highest, stable-low participants scored lowest, and the remaining participants fell between them (Fig. 6B; Data file S17). With cPLS and a 15-gene panel, mean CAS was 1.45 in the stable-high group, 0.98 in the intermediate group, and 0.70 in the stable-low group. This ordering was maintained across all tested panel sizes with cPLS and all but the largest panel with PCA (Data file S17). Thus, despite substantial variability among individual samples, the average scores reproduced the amplitude differences identified from full time-series measurements. These results support further evaluation of small gene panels; a fixed clinical assay still requires validation.

#### cPLS distinguishes high- and low-amplitude samples across gene panels

Next, we evaluated the probability that CAS from a randomly selected stable-high sample exceeded CAS from a stable-low sample. With cPLS, this probability was 88–92% across panels containing 10–73 genes, compared with 50% expected by chance (Fig. 6C; Data file S18). Averaging CAS across two randomly selected samples per group increased this probability to 96–98% across the same panel sizes (Fig. 6C; Data file S18).

PCA performed comparably with small, selected gene panels, reaching 85–86% with 10–20 genes. However, performance declined substantially as additional genes were included, approaching chance with larger panels. In contrast, cPLS maintained strong discrimination across nearly the entire panel-size range (Fig. 6C; Data file S18). This difference suggests that incorporating known circadian phase during reference construction may improve robustness to gene-panel composition, whereas unsupervised PCA may capture variation unrelated to rhythmic timing.

These estimates remain exploratory. The stable-high and stable-low groups each contained only two participants, and the phenotypes were defined using the same cohort in which CAS was evaluated. Participant-level bootstrap intervals were therefore wide; for example, cPLS was 0.91 (95% CI, 0.80–0.99) with 15 genes and 0.88 (0.78–0.96) with 73 genes (Data file S18). The 15-gene panel was also selected using the evaluated data. Consequently, these results describe discrimination within this cohort rather than validated performance in independent individuals.

#### Individual CAS distributions and projected geometry support the amplitude differences

At the participant level, the 15-gene cPLS model yielded median CAS values of 1.59 and 1.32 for the two stable-high individuals, compared with 0.59 and 0.78 for the two stable-low individuals (fig. S3B; Data file S17). Scores varied across samples within each participant, while intermediate participants showed overlapping distributions, consistent with their unstable time-series amplitude rankings.

The underlying two-dimensional projections showed partial temporal organization, with samples progressing through the reference space according to collection time, although trajectories were substantially less regular than the idealized orbits observed in simulation (fig. S3C; Data file S18). Because each participant was evaluated using a separately fitted reference, the resulting trajectories cannot be interpreted as positions within one common coordinate space. Nevertheless, their temporal structure was consistent with the reference models capturing rhythmic variation in gene expression.

Together, these results provide an initial demonstration that CAS can distinguish human participants with consistently different time-series-derived transcriptional amplitudes. These findings demonstrate feasibility in human hair follicles and motivate evaluation across additional sample types, including skin(11), nasal epithelial cells, blood (such as CD14+ monocytes (26)), and biopsies(14), as well as in larger independent cohorts.

## Discussion

We developed RADIUS to estimate circadian transcriptional amplitude from a single biological sample and evaluated it in simulations and four biological applications. Under idealized conditions, radial distance in a two-dimensional circadian reference space scaled directly with transcriptional amplitude. In experimental data, CAS recovered amplitude differences associated with genetic clock disruption and feeding schedules, alcohol exposure, and aging. In human hair follicles, CAS distinguished individuals with consistently high and low transcriptional amplitude, with cPLS retaining discrimination using panels as small as 10–15 genes. However, performance varied across biological contexts. CAS did not consistently recover amplitude reductions in diet-induced liver pathology, and simulations showed that changes in gene expression unrelated to amplitude can distort radial distance. Together, these findings support the feasibility of single-sample amplitude estimation while identifying current limits to its generalizability.

### A complementary dimension of circadian measurement

Single-sample molecular methods can estimate circadian phase, answering the question, “What time is it?” RADIUS addresses a complementary question: “How strong is the clock?” In a circadian reference space, angular position reflects phase, while radial distance provides a proxy for relative transcriptional amplitude. Once the reference is established, CAS can be calculated from a single sample, potentially making amplitude assessment practical at scale. However, CAS estimates relative transcriptional amplitude and does not, by itself, establish endogenous clock function or clinical significance.

### The geometry reveals both the potential and limitations of CAS

Across applications, projected expression trajectories helped explain when radial distance was informative. In feeding experiments, progressively weaker transcriptional amplitudes corresponded to progressively smaller orbits, reproducing the geometric relationship predicted by simulation. The same fixed reference detected amplitude weakening following alcohol exposure, although it did not reproduce the relative magnitude of the effects. In contrast, diet-induced liver pathology produced shifts in projected position that did not consistently translate into smaller radii, despite reduced amplitude in the full time-series data. Such displacement may reflect changes in gene expression unrelated to rhythmic amplitude, consistent with the geometric vulnerabilities identified in our simulations. Aging revealed a different limitation. In adrenal gland, aged samples showed both smaller orbits and loss of the expected phase order, suggesting that changes in transcriptional amplitude and circadian phase organization may not be fully captured by a single score. Together, these findings indicate that CAS can detect relative differences in transcriptional amplitude, but the magnitude of CAS changes does not always accurately reflect the amplitude differences measured by time-series analysis. This discrepancy may be reduced by optimizing reference construction and gene selection to account for tissue-specific transcriptional properties and biological conditions (see below).

### Generalizability depends on both the reference and the biological context

A central feature of our evaluation was the avoidance of condition-specific optimization. We used a single Hughes-trained reference across feeding and liver disease experiments, tissue-specific references constructed from young mice in the aging analysis, and leave-one-participant-out references in human hair follicles. These applications tested two forms of generalizability: whether a fixed model transfers across biological perturbations and whether the same geometric framework can be applied across tissues and species using appropriate references. The results highlight the importance of this distinction. The fixed liver reference recovered the expected ordering or direction of amplitude differences in several held-out conditions but failed in diet-induced liver pathology. Meanwhile, tissue-specific and participant-held-out references extended the framework to other biological settings without establishing that a universal reference would suffice. Reference construction also mattered: cPLS maintained discrimination across a range of gene-panel sizes in human hair follicles, whereas PCA performance declined as more genes were included. Together, these findings suggest that successful application of RADIUS will require reference representations that preserve amplitude-related variation while minimizing sensitivity to other sources of transcriptional heterogeneity.

An alternative approach is to incorporate diverse biological perturbations into reference construction and gene-panel selection. Training on samples spanning a range of circadian states may yield more robust reference models and compact gene panels that retain sensitivity across biological conditions. This strategy complements the fixed-reference approach and could be evaluated using independent perturbations not included in model development.

### Limitations and interpretation

Several limitations qualify these findings. First, the time-series-derived amplitude benchmarks are estimates that depend on temporal sampling, rhythmicity criteria, gene selection, and amplitude normalization. Some datasets had limited biological replication, and gene-bootstrap confidence intervals do not capture uncertainty across animals or individuals. Selecting rhythmic genes from the reference condition may also inflate apparent amplitude differences, particularly in the aging analysis. Differences in experimental platforms, sampling designs, and biological conditions further complicate comparisons across studies. Second, several evaluations were not fully independent of model development. Gene-panel sizes were selected using the datasets subsequently evaluated; young samples were used both to construct aging references and as comparison groups; and high- and low-amplitude human participants were identified within the same cohort used to assess CAS. The human analysis was further limited to two participants at each extreme, with uncertain rankings among intermediate individuals. Finally, CAS sensitivity to reference construction, gene composition, expression shifts, and phase distribution remains incompletely characterized, including under the normalization procedures used for experimental samples.

### Future directions

Further development should prioritize identifying the smallest gene panel that provides reliable amplitude estimates. Reference construction and gene-panel selection should be evaluated in independent datasets, with particular attention to robustness, calibration, and separating amplitude changes from shifts in baseline expression or other features of transcriptional state. Additional simulations incorporating the full experimental preprocessing pipeline could help distinguish correctable geometric distortions from fundamental limitations of radial estimation. Larger human studies with dense longitudinal sampling and defined perturbations are needed to establish whether CAS reliably detects within-person changes in amplitude, rather than only differences between selected individuals. Such studies should also evaluate clinically accessible specimens, cross-platform reproducibility, and whether a small number of phase-spaced samples improves precision prospectively. Ultimately, the clinical value of CAS will depend on whether it captures biologically meaningful variation associated with physiological function, disease trajectories, or responses to circadian interventions.

## Methods

We developed RADIUS using simulations and evaluated its performance across four applications involving published transcriptomic time series: time-restricted feeding, liver disease, and aging in mice, and natural variation in human hair follicles. Each application followed the same two-step approach.

First, we used densely sampled time series to establish reference differences in circadian transcriptional amplitude between conditions or individuals. Second, we tested whether CAS, calculated from individual samples, recovered those differences. We evaluated gene-panel sizes and reference-building methods without optimizing models separately for individual perturbations. All analyses were performed in R 4.4.2, with package dependencies recorded in renv.lock.

### Datasets

#### Mouse liver: feeding schedules and genetic clock disruption

We assembled eight experiments from three published studies. We used the Hughes et al. dataset (GSE11923) as the reference. It comprised 48 hourly liver transcriptomic samples collected over 48 hours from wild-type mice fed standard chow ad libitum under constant darkness (Affymetrix microarray). Sample times were assigned from GEO annotations (CT18–CT65) and folded onto a 24-hour cycle.

Seven additional experiments were held out for evaluation. Vollmers et al. provided wild-type mice receiving sleep-phase time-restricted feeding (TRF; GSE13060) and Cry1/Cry2 double-knockout (CDKO) mice receiving ad libitum feeding or sleep-phase TRF (GSE13062), using the same microarray platform under constant darkness. Chaix et al. (GSE102072) provided wild-type and CDKO mice receiving ad libitum feeding or active-phase TRF under a light-dark cycle and high-fat diet (RNA-seq).

Hughes and Vollmers CEL files (96 total) were jointly normalized using robust multi-array average (RMA) on platform GPL1261. Chaix expression values were transformed as log2(FPKM + 1). No cross-platform batch correction was applied.

The seven held-out experiments comprised 87 samples: 48 from Vollmers and 39 from Chaix. For group-level analyses, samples were pooled into CDKO ad libitum (n = 20), CDKO with TRF (n = 20), and wild type (n = 47). The CDKO with TRF group included both sleep-phase and active-phase feeding restriction. No held-out samples contributed to reference-model fitting.

#### Mouse liver: disease models

We analyzed three published models of liver pathology, comprising four disease-control contrasts. Acute and chronic alcohol exposure were evaluated using GSE132103 (Gaucher et al., 2019), containing liver RNA-seq from male C57BL/6J mice. The acute model compared a single ethanol gavage with a dextrose control (ZT1, 4, 8, 12, 16, and 20). The chronic model compared six weeks of ethanol liquid diet with pair-fed controls (ZT0, 4, 8, 12, 16, and 20). Each treatment and control arm contained 18 samples, with three samples per time point. Expression values were transformed as log2(FPKM + 1).

Diet-induced pathology was evaluated using GSE217492 (de Assis, Oster et al.), comparing chow with a choline-deficient, high-fat diet (cdHFD). Liver RNA-seq samples were collected at ZT2, 8, 14, and 20. The 32 samples were analyzed separately by sex: 8 controls and 7 cdHFD samples in females, and 8 controls and 9 cdHFD samples in males. Raw counts were converted to counts per million (CPM) and transformed as log2(CPM + 1). For duplicated gene symbols, the row with the highest mean expression was retained.

Each disease condition was compared exclusively with its corresponding experimental control.

#### Mouse aging

We analyzed GSE201207 (Wolff et al., 2023), comprising RNA-seq time series from heart, adrenal gland, kidney, lung, hypothalamus, and skeletal muscle in male mice aged 6, 18, or 27 months. Animals were maintained under constant darkness before tissue collection. Each tissue and age group was sampled at 12 time points, every four hours from CT18 to CT62. The original study pooled two animals per time point, yielding one sequenced expression profile per tissue, age group, and sampling time.

Primary analyses compared young (6-month) and aged (18-month) mice. The 27-month group was included only in a supplementary time-series analysis and was not evaluated using CAS. Expression values were transformed as log2(CPM + 1). For each duplicated gene symbol, we retained the row with the highest mean expression.

#### Human hair follicles

We analyzed published data from Maier et al. (PNAS, 2026). Thirteen healthy participants maintained regular sleep-wake schedules for one week before self-collecting approximately 10 hair follicles every three hours over approximately 33 hours during normal daily activities. Gene expression was measured using a targeted 73-gene NanoString panel and analyzed on the log2 scale. Sampling times were expressed relative to each participant’s dim light melatonin onset (DLMO).

Ten of 156 samples contained no expression data and were removed. Of the remaining 146 samples, one (S35, participant L3) was excluded using a label-independent quality-control rule based on three sample-level distance and scale metrics. A sample was excluded when robust z-scores exceeded 3.5 for all three metrics. The final dataset contained 145 samples, with 9–12 samples per participant.

### Ground-truth transcriptional amplitude

#### Cosinor fitting and amplitude estimation

For each gene within each experimental condition or participant, we fitted a fixed-period, 24-hour cosinor model by ordinary least squares:

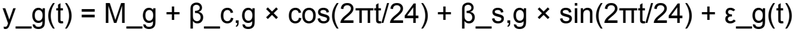

where y_g(t) is expression of gene g at time t, M_g is the mesor, and β_c,g and β_s,g are the cosine and sine coefficients. Rhythmic amplitude was defined as the fitted peak-to-mesor difference:

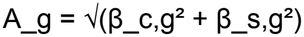

Rhythmicity was assessed using the overall model F test.

#### Mouse gene selection and panel construction

For mouse liver, we defined the rhythmic gene pool using the Hughes reference dataset (Benjamini–Hochberg-adjusted p < 0.01). We ranked the resulting approximately 3,900 genes by fitted amplitude. We constructed nested panels containing the top N = 10, 25, 50, 75, 100, 150, 200, 300, 500, 750, 1,000, 1,500, 2,000, and 3,000 genes, together with the complete rhythmic pool. The gene pool and ranking are provided in Datafile S3.

For aging, rhythmic genes were identified separately in each tissue using the young-animal time series (nominal cosinor p ≤ 0.05), then ranked by young-animal amplitude. The nominal threshold was used because an adjusted p < 0.01 threshold identified no rhythmic genes in adrenal gland or hypothalamus and at most 205 genes (kidney) in any tissue. The resulting tissue-specific pools contained approximately 2,300–5,300 genes. Pools, rankings and amplitudes are provided in Data file S11. The same nested panel sizes were used, capped at each tissue’s available gene count.

#### Mouse amplitude benchmarks

For each gene, we calculated the log2 ratio of fitted amplitude between a test condition and its comparator, flooring amplitudes at 0.01:

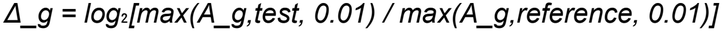

Comparators were Hughes for feeding experiments, matched experimental controls for liver disease, and young animals from the same tissue for aging. Each panel’s aggregate amplitude difference was the median gene-level log2 ratio. Negative values indicated lower rhythmic amplitude in the test condition.

Percentile-based 95% confidence intervals were calculated by bootstrapping genes (1,000 resamples for group-level, disease, and aging comparisons; 500 for individual feeding-condition estimates). These intervals describe variation across genes rather than independent animals.

For feeding experiments, we additionally compared the ordering of experiments under raw fitted amplitude and the log2 amplitude ratio, evaluated cross-study reproducibility of gene-level changes using Spearman correlation, and tested consistency of the three-group ordering across panel sizes.

For liver disease, we examined two additional gene subsets within the Hughes rhythmic pool: 13 of 22 predefined core clock genes that were present in the rhythmic pool and metabolic genes from the union of nine mouse MSigDB Hallmark gene sets (adipogenesis, bile acid metabolism, cholesterol homeostasis, fatty acid metabolism, glycolysis, heme metabolism, oxidative phosphorylation, peroxisome, and xenobiotic metabolism). Results for these panels and for each panel size are provided in Data file S9. We recorded consistency in the direction of amplitude change across panel sizes and the proportion of bootstrap intervals excluding zero. No additional formal hypothesis tests were performed on aggregate amplitude ratios.

#### Human time-series amplitude benchmarks

Because the hair-follicle dataset lacked an external reference cohort or experimental perturbation, we characterized relative transcriptional amplitude among participants using their full time series, independently of CAS. For each participant and gene, we fitted a 24-hour cosinor using at least six nonmissing observations. Gene amplitudes were standardized relative to the other 12 participants, and each participant’s aggregate amplitude score was the median standardized amplitude across available genes (minimum three finite values).

Genes were ranked independently of the evaluated participant using a cosinor fitted to pooled samples from the remaining 12 participants (minimum 20 observations per gene). We evaluated 15 nested panels (5–73 genes) and three fixed panels: core clock genes, the 17-gene final panel from Maier et al., and the full 73-gene panel, producing 18 rankings per participant.

Ranking robustness was assessed using permutation tests and intraclass correlation (Data file S15). Between-participant amplitude structure was evaluated using 2,000 permutations of participant labels within genes, with the variance of participant median standardized amplitudes as the test statistic.

Participants were designated stable-high or stable-low when they occupied the corresponding outer third in at least 16 of 18 rankings and never entered the opposite outer third. This tolerance was selected after inspecting the results, following an initially stricter criterion that identified only one stable-low participant. The resulting groups were M7 and O7 (stable-high), R3 and Z7 (stable-low), and nine intermediate participants. These exploratory classifications served as the time-series-derived benchmark for CAS evaluation.

### RADIUS algorithm and Circadian Amplitude Score (CAS)

#### Within-sample normalization

Before reference fitting and projection, each sample was centered by subtracting its mean expression across the selected panel genes. This within-sample normalization (WSN) uses only expression values from the sample being evaluated, without gene-specific rescaling.

WSN was applied consistently to training, reference-reprojection, and held-out samples. PCA and cPLS additionally used frozen gene-specific centering parameters estimated from the reference-training samples; ridge regression used no additional centering.

#### Reference-space construction

We evaluated three methods for mapping multigene expression into a two-dimensional circadian reference space. For phase-supervised methods, the target coordinates were the cosine and sine of known reference phase:

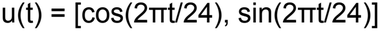

The methods differed in how the expression-to-coordinate transformation was learned.

##### Principal component analysis (PCA)

We retained the first two principal components of the centered, unscaled reference expression matrix. Scores were aligned to the cosine-sine phase targets using an orthogonal Procrustes rotation, preserving radial distances while orienting the axes relative to phase. Component selection itself did not use phase information.

##### Ridge regression

We fitted an L2-regularized multivariate linear regression model to predict cosine-sine phase targets from normalized expression. The penalty was selected from a grid spanning 0.01 to 10⁶, subject to criteria requiring a nondegenerate reference trajectory and strong subspace agreement with PCA and cPLS (canonical cosines > 0.9).

##### Circular PLS (cPLS)

We fitted a two-component partial least squares (PLS) regression model (plsr, without scaling) using normalized expression and cosine-sine phase targets. Unlike PCA, cPLS uses phase information during fitting to identify expression components associated with circadian timing.

#### Projection and CAS calculation

Following reference fitting, model parameters were held fixed. New samples underwent the same normalization and were projected into the learned two-dimensional space without refitting. For projected coordinates z₁ and z₂, radial distance was:

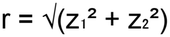

CAS was calculated as:

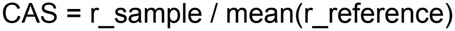

The denominator was the mean radius of reference-training samples projected through their own fitted model. Thus, CAS = 1 corresponds to the mean reference radius, while values below or above 1 represent smaller or larger radial distances. Angular position, calculated as atan2(z₂, z₁), provides a phase-related coordinate whose accuracy depends on the reference geometry.

For orbit visualizations, reference samples were reprojected through their fitted models and connected in phase order. These trajectories describe in-sample reference geometry. When a panel gene was absent from a held-out dataset, it was excluded from the sample mean used for within-sample centering and then contributed no signal to the projection: it was dropped for PCA and ridge, and set to its training-set mean for PLS.

### Simulation studies

#### Idealized circadian gene expression

We simulated 24 genes with noiseless cosine waveforms, identical mesor (5) and amplitude (2), and acrophases distributed evenly at one-hour intervals.

Expression was sampled hourly over 24 hours. We fitted a centered, unscaled PCA model to the reference profiles and projected all additional simulated profiles into that fixed space, using reference-mean centering without within-sample normalization.

We examined amplitudes reduced to 50% or increased to 150% of the reference and evaluated the amplitude-radius relationship across 0.25–2 times the reference amplitude using linear regression through the origin.

#### Departures from idealized rhythmicity

We characterized acrophase distribution, amplitude, mesor, and cosinor goodness of fit in the Hughes rhythmic gene pool. Guided by these observations, we introduced five departures independently into the idealized simulation at three severity levels, while holding mean rhythmic amplitude constant:

##### Added noise

Independent Gaussian noise at each sampling time (SD 0.10, 0.15, and 0.25 log2-expression units; 12 replicates per hour), informed by Hughes cosinor residual variation.

##### Mesor heterogeneity

Random gene-specific baseline offsets (between-gene SD 1.0, 2.0, and 3.5; 10 simulated panels), informed by bootstrapped Hughes gene panels.

##### Non-sinusoidal waveforms

Phase transformation θ_w = θ + k × sin(θ), with k = 0.3, 0.6, and 0.9, preserving peak-to-trough amplitude while changing waveform shape.

##### Uneven acrophase distributions

Gene acrophases sampled from von Mises distributions centered at ZT6, with concentration κ = 0.25, 0.5, and 1.5.

##### Amplitude-phase coupling

Gene amplitudes modulated by a × [1 + α × cos(2(φ − μ))], with α = 0.1, 0.2, and 0.4.

All perturbed profiles were projected into the original PCA reference without refitting. We quantified bias as the difference between mean projected radius and reference radius, and variability as the standard deviation of projected radii. The most severe perturbations intentionally exceeded variation observed in Hughes. No formal significance tests were performed.

### Evaluation of CAS

#### Feeding schedules

PCA, ridge, and cPLS references were fitted using Hughes samples for each nested gene panel and evaluated in 87 held-out samples. We summarized mean CAS by biological group and panel size.

To assess individual-sample discrimination, we calculated, by exact enumeration of all sample triples, the probability that one randomly drawn sample from each of the three groups satisfied the expected ordering (CDKO ad libitum < CDKO with TRF < wild type), with a chance probability of ⅙. For k > 1 samples, we took 2,000 random draws.

The working panel size (1,500 genes) was selected from the maximum of a LOESS-smoothed curve (span 0.75, log10 panel size) of the mean PCA and cPLS ordering probabilities. Because selection used the evaluated samples, performance estimates at this panel size were not independently validated.

At 1,500 genes, pairwise group differences were summarized using Cohen’s d with pooled standard deviations. We also evaluated averaging k = 1–15 samples per group across 2,000 random draws. Samples were drawn either randomly with replacement or by distributing target phases evenly around the circadian cycle from a random starting phase and selecting the nearest available samples using model-estimated phase.

#### Liver disease

We applied the fixed Hughes-trained, 1,500-gene cPLS model from the feeding analysis without retraining. Per-sample scores are provided in Data file S10. Within each disease-control contrast, we quantified differences as:

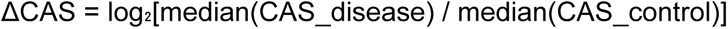

Percentile-based 95% confidence intervals were obtained by separately bootstrapping samples from each arm (2,000 resamples). We compared the direction and magnitude of CAS effects with the time-series amplitude benchmarks at 1,500 genes. Ground-truth sensitivity was additionally examined across panels containing 750–3,000 genes.

#### Aging

We evaluated adrenal gland and kidney, the tissues with the largest and smallest time-series-derived amplitude reductions. For each tissue, a separate two-component cPLS reference was fitted using young-animal samples and the top 1,500 genes ranked by young-animal amplitude. Aged samples were projected without refitting; young samples were scored in-sample. Per-sample scores are provided in Data file S13.

Age-associated differences were summarized as the log2 ratio of median CAS (aged versus young), with 95% percentile bootstrap intervals from 2,000 resamples, and Cohen’s d using pooled standard deviations.

Single-sample discrimination was assessed as the probability that mean CAS was lower in randomly selected aged than young samples (chance = 0.5). We evaluated k = 1–12 samples per group using 2,000 draws per condition (Data file S14); for k = 1 the probability was calculated exactly) comparing random and phase-spaced sampling as described above.

#### Human hair follicles

We used leave-one-participant-out reference fitting. For each participant, PCA and two-component cPLS references were fitted using samples from the other 12 participants and gene rankings excluding the evaluated participant. cPLS models used cosine-sine targets based on DLMO-referenced internal time. Ridge regression was not evaluated.

CAS discrimination between stable-high and stable-low participants was assessed across the 15 nested and three fixed gene panels. The primary metric was the probability that a randomly selected stable-high sample had a higher CAS than a stable-low sample, with ties contributing 0.5. For one sample per group, this probability is equivalent to the area under the receiver operating characteristic curve (AUROC).

To assess additional sampling, we averaged CAS over two distinct samples per group and enumerated eligible pairs. Participant-level 95% bootstrap intervals were calculated from 2,000 resamples of the two stable-high and two stable-low participants, using matched resamples across methods and panel sizes.

For participant-level visualizations, the 15-gene panel was selected from the maximum of a LOESS-smoothed curve (span 0.75, log10 panel size) of mean PCA and cPLS discrimination probabilities. Selection used the same evaluated participants and may produce optimistic performance estimates. Sample-level Cohen’s d values were treated as descriptive because they did not account for repeated measurements within participants.

### Reproducibility

Analyses were conducted in R 4.4.2 using version-controlled scripts, fixed random seeds, and package dependencies recorded in renv.lock. Scripts included simulate_cas.R, timeseries_mo_TRF.R, cas_mo_TRF.R, timeseries_mo_liver_disease.R, cas_mo_liver_disease.R, timeseries_mo_aging.R, cas_mo_aging.R, timeseries_hu_hairfollicle.R, and cas_hu_hairfollicle.R, together with supporting data loaders. The scripts and their seeds are documented in the code repository.

CAS analyses reused the corresponding timeseries preprocessing code. Intermediate panel evaluations were cached as RDS files; reproducibility requires regenerating caches following upstream changes to preprocessing or model specifications.

## Supporting information

DatafileS1

DatafileS2

DatafileS3

DatafileS4

DatafileS6

DatafileS5

DatafileS7

DatafileS8

DatafileS9

DatafileS10

DatafileS11

DatafileS12

DatafileS13

DatafileS14

DatafileS15

DatafileS16

DatafileS17

DatafileS18

## Data, Materials, and Software Availability

All analyses used previously published datasets. Mouse liver transcriptomic data are available from GEO under GSE11923 (20), GSE13060 and GSE13062 (21), GSE102072 (22), GSE132103 (24), and GSE217492 (25). Mouse aging data are available under GSE201207 (16). Human hair-follicle data were obtained from the supplementary files of Maier et al. (15).

No new sequencing data were generated. Analysis code is maintained at https://github.com/MarcDRuben/How-well-is-the-clock-working- and includes simulation, time-series amplitude, and CAS evaluation procedures, together with an renv.lock file. A versioned archival release and DOI will be provided upon publication.

## Acknowledgments

This work is supported by Cincinnati Children’s Hospital Medical Center, and by the National Institutes of Health, National Heart, Lung, and Blood Institute (R01HL173976) and National Institute of Neurological Disorders and Stroke (R01NS117457).

## Author Contributions

J.B.H., M.D.R., A.L., and J.K.P. designed the research; J.B.H. and M.D.R. developed the methodology; M.D.R. and J.B.H. performed the analyses; and M.D.R., J.B.H., and J.K.P. wrote the manuscript.

## Supplemental Figures (fig. S1, fig. S2, fig. S3)

**Fig. S1.**
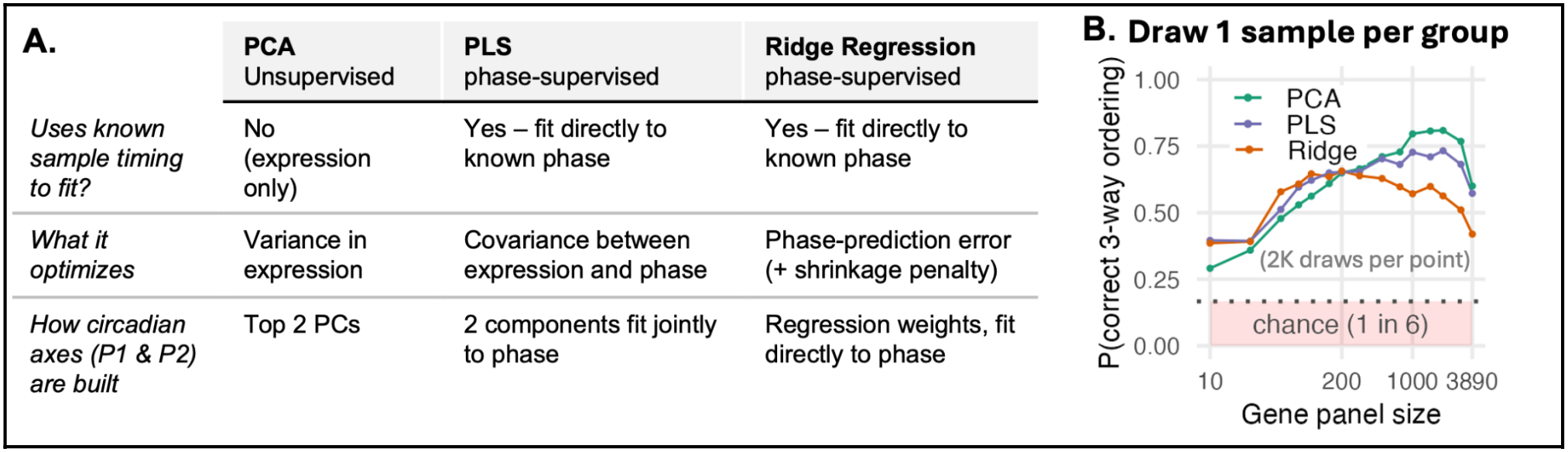
Reference-space construction methods and their single-sample performance. **(A)** Comparison of the three methods used to map multigene expression into a two-dimensional circadian reference space (Methods, RADIUS algorithm and Circadian Amplitude Score). PCA is unsupervised, whereas PLS and ridge regression are fit to the cosine and sine of known sample phase. **(B)** Probability of correctly ordering one randomly drawn sample from each group (CDKO ad libitum < CDKO with TRF < wild type) as a function of gene-panel size, calculated by exact enumeration of all sample triples, for PCA (teal), PLS (purple), and ridge regression (orange). The shaded band marks chance (1 in 6).

**Fig. S2.**
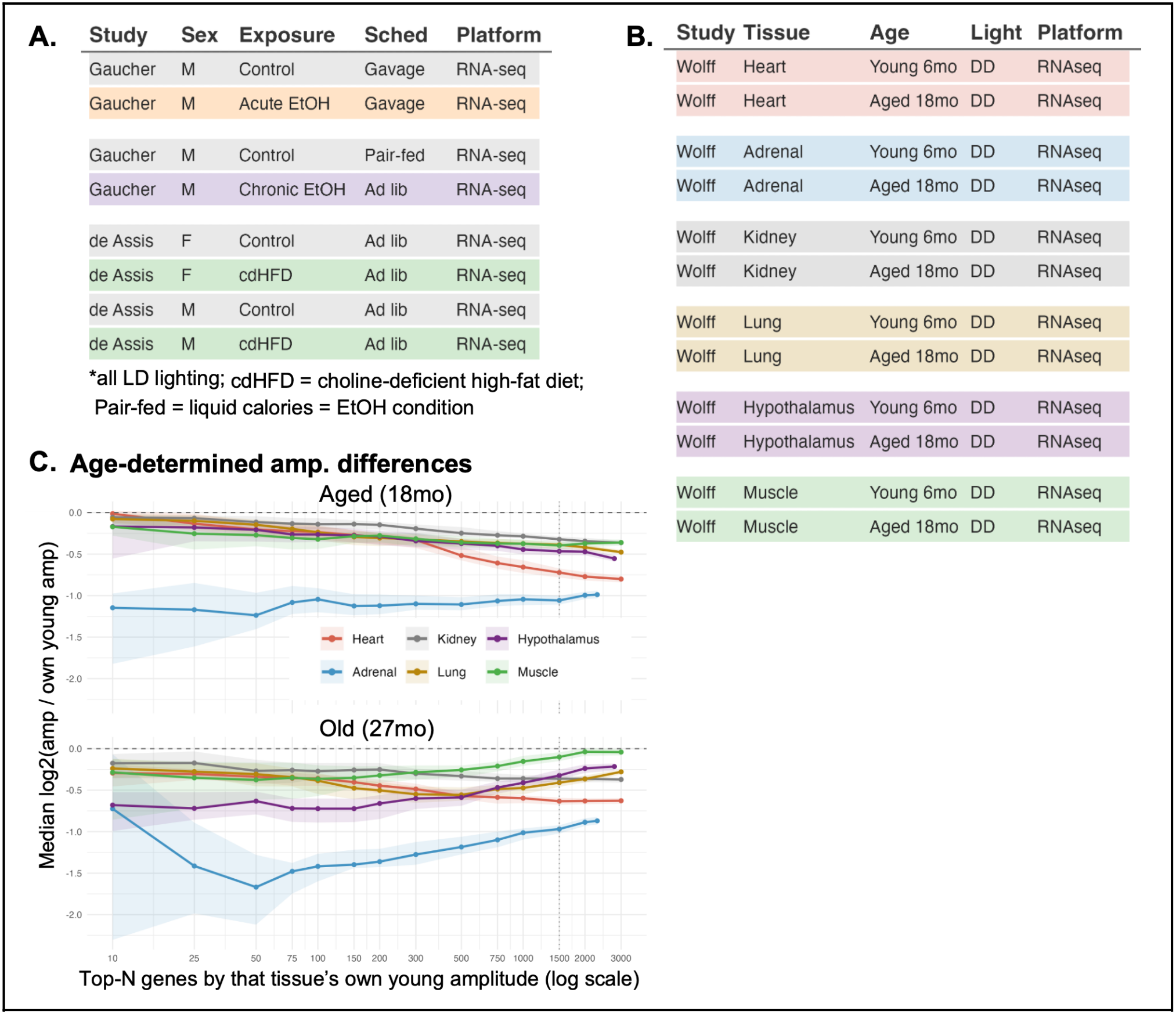
**(A)** Overview of the four disease–control contrasts, with each control arm shown above its disease arm. Columns indicate study (Gaucher, GSE132103; de Assis, GSE217492), sex (M, male; F, female), exposure (acute EtOH, single ethanol gavage; chronic EtOH, six-week ethanol liquid diet; cdHFD, choline-deficient high-fat diet), schedule (Gavage; Pair-fed, the control for chronic EtOH; Ad lib, ad libitum), and expression platform (RNA-seq). Disease arms are shaded as in Fig. 4 (acute EtOH, orange; chronic EtOH, purple; cdHFD, green) and controls are gray. Sample sizes (control/disease) are 18/18 for acute and chronic EtOH, 8/7 for cdHFD females, and 8/9 for cdHFD males, sampled at ZT1, 4, 8, 12, 16, and 20 (acute EtOH), ZT0, 4, 8, 12, 16, and 20 (chronic EtOH), and ZT2, 8, 14, and 20 (cdHFD). **(B)** Overview of the aging dataset (Wolff et al.): six tissues, each with young (6 mo) and aged (18 mo) groups, collected under constant darkness (DD) and profiled by RNA-seq; rows are shaded by tissue as in Fig. 5A. Each group was sampled every 4 h from CT18 to CT62 (12 time points, one pooled sample each). **(C)** As in Fig. 5A for aged (18 mo) and old (27 mo) animals, each relative to young animals of the same tissue; the dotted line marks 1,500 genes.

**Fig. S3.**
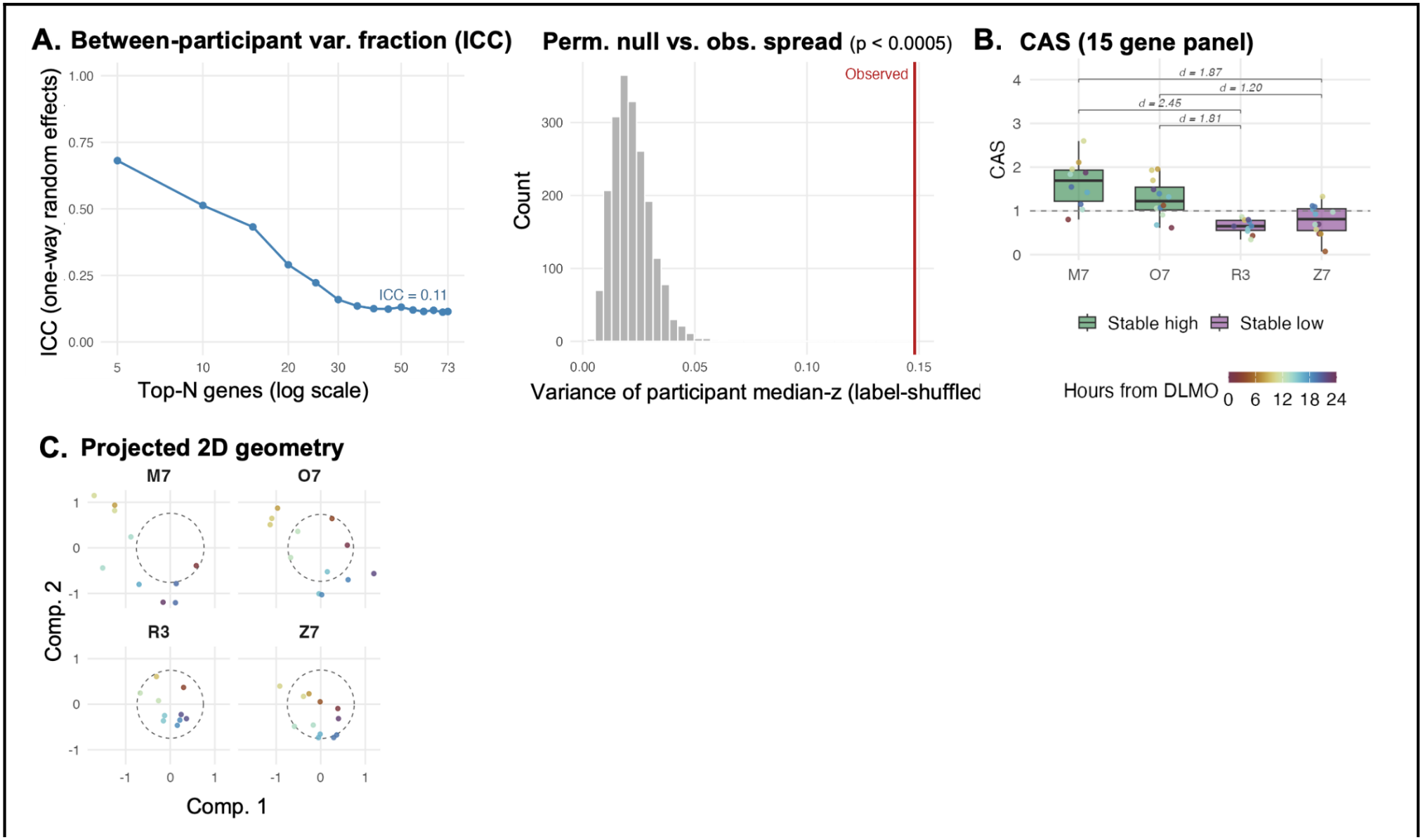
Supporting analyses for human hair-follicle amplitude and CAS. **(A)** Between-participant variation in transcriptional amplitude. Left, intraclass correlation coefficient (ICC; one-way random effects, genes as repeated measures) of LOPO-standardized gene amplitudes by gene-panel size (top-N genes; log scale); the value at the full 73-gene panel is labeled. Right, permutation null for the full panel: variance of participant median standardized amplitudes after shuffling participant labels within genes (2,000 permutations; grey histogram). The red line marks the observed variance (permutation p < 0.0005). **(B)** Single-sample CAS for the four benchmark participants (stable high: M7, O7; stable low: R3, Z7) using the 15-gene panel and PLS LOPO references. Boxes show medians and interquartile ranges, and whiskers extend to 1.5 × IQR. Points are individual samples, colored by hours from dim light melatonin onset (DLMO; internal time mod 24). Fill indicates stability class as in Fig. 6A. Dashed line, CAS = 1. Brackets give Cohen’s d for each stable-high versus stable-low participant pair. These are descriptive only, because samples within a participant are not independent. The 15-gene panel was selected as the maximum of a LOESS-smoothed curve of mean PCA and PLS discrimination using the same participants, so it may be optimistic. **(C)** Two-dimensional PLS projections of each benchmark participant’s samples, colored by hours from DLMO. Each panel is a separate LOPO reference fitted on the other 12 participants, so panels are not positions in a common coordinate space. Dashed circle, that reference’s mean training radius (CAS = 1) in its aligned space. Samples show partial organization by collection time.

### DataFiles

1. DatafileS1_Sim_deviation_samples.csv
2. DatafileS2_Sim_deviation_summary.csv
3. DatafileS3_TRF_cosinor_gene_level.csv
4. DatafileS4_TRF_cosinor_condition_level.csv
5. DatafileS5_TRF_cas_sample_level.csv
6. DatafileS6_TRF_cas_Pcorrect_sweep.csv
7. DatafileS7_TRF_cas_Pcorrect_PLS_1500.csv
8. DatafileS8_liver_disease_cosinor_gene_level.csv
9. DatafileS9_liver_disease_cosinor_contrast_level.csv
10. DatafileS10_liver_disease_cas_sample_level.csv
11. DatafileS11_aging_cosinor_gene_level.csv
12. DatafileS12_aging_cosinor_panel_level.csv
13. DatafileS13_aging_cas_sample_level.csv
14. DatafileS14_aging_cas_Pcorrect_sample_size.csv
15. DatafileS15_hairfollicle_amplitude_rank_by_panel.csv
16. DatafileS16_hairfollicle_amplitude_icc_permutation.csv
17. DatafileS17_hairfollicle_cas_sample_level.csv
18. DatafileS18_hairfollicle_cas_Pcorrect.csv

## References

1. A. Patke, M. W. Young, S. Axelrod, Molecular mechanisms and physiological importance of circadian rhythms. Nat. Rev. Mol. Cell Biol. (2019). 10.1038/s41580-019-0179-2.

2. K. H. Cox, J. Takahashi, Circadian Clock Genes and the Transcriptional Architecture of the Clock Mechanism. J. Mol. Endocrinol. (2019). 10.1530/JME-19-0153.

3. A. B. Fishbein, K. L. Knutson, P. C. Zee, Circadian disruption and human health. J. Clin. Invest. 131 (2021).

4. F. Rijo-Ferreira, J. S. Takahashi, Genomics of circadian rhythms in health and disease. Genome Med. 11, 82 (2019).

5. E. B. Klerman, et al., Keeping an eye on circadian time in clinical research and medicine. Clin. Transl. Med. 12, e1131 (2022).

6. M. D. Ruben, D. F. Smith, G. A. FitzGerald, J. B. Hogenesch, Dosing time matters. Science 365, 547–549 (2019).

7. C. R. Cederroth, et al., Medicine in the Fourth Dimension. Cell Metab. 30, 238–250 (2019).

8. H. R. Ueda, et al., Molecular-timetable methods for detection of body time and rhythm disorders from single-time-point genome-wide expression profiles. Proc. Natl. Acad. Sci. U. S. A. 101, 11227–11232 (2004).

9. N. Wittenbrink, et al., High-accuracy determination of internal circadian time from a single blood sample. J. Clin. Invest. (2018). 10.1172/JCI120874.

10. R. Braun, et al., Universal method for robust detection of circadian state from gene expression. Proc. Natl. Acad. Sci. U. S. A. (2018). 10.1073/pnas.1800314115.

11. G. Wu, et al., A population-based gene expression signature of molecular clock phase from a single epidermal sample. Genome Med. 12, 73 (2020).

12. G. Wu, et al., Population-level rhythms in human skin with implications for circadian medicine. Proc. Natl. Acad. Sci. U. S. A. 115, 12313–12318 (2018).

13. J. J. Hughey, T. Hastie, A. J. Butte, ZeitZeiger: supervised learning for high-dimensional data from an oscillatory system. Nucleic Acids Res. 44, e80 (2016).

14. R. C. Anafi, L. J. Francey, J. B. Hogenesch, J. Kim, CYCLOPS reveals human transcriptional rhythms in health and disease. Proceedings of the National Academy of Sciences 114, 5312–5317 (2017).

15. B. Maier, et al., HairTime: A noninvasive assay for estimating circadian phase from a single hair sample. Proc. Natl. Acad. Sci. U. S. A. 123, e2514928123 (2026).

16. C. A. Wolff, et al., Defining the age-dependent and tissue-specific circadian transcriptome in male mice. Cell Rep. 42, 111982 (2023).

17. S. Deota, et al., Diurnal transcriptome landscape of a multi-tissue response to time-restricted feeding in mammals. Cell Metab. 35, 150–165.e4 (2023).

18. L. Talamanca, C. Gobet, F. Naef, Sex-dimorphic and age-dependent organization of 24-hour gene expression rhythms in humans. Science 379, 478–483 (2023).

19. M. E. Hughes, et al., Guidelines for Genome-Scale Analysis of Biological Rhythms. J. Biol. Rhythms 32, 380–393 (2017).

20. M. E. Hughes, et al., Harmonics of Circadian Gene Transcription in Mammals. PLoS Genetics [Preprint] (2009). Available at: 10.1371/journal.pgen.1000442.

21. C. Vollmers, et al., Time of feeding and the intrinsic circadian clock drive rhythms in hepatic gene expression. Proc. Natl. Acad. Sci. U. S. A. 106, 21453–21458 (2009).

22. A. Chaix, T. Lin, H. D. Le, M. W. Chang, S. Panda, Time-restricted feeding prevents obesity and metabolic syndrome in mice lacking a circadian clock. Cell Metab. 29, 303–319.e4 (2019).

23. D. Lakens, Calculating and reporting effect sizes to facilitate cumulative science: a practical primer for t-tests and ANOVAs. Front. Psychol. 4, 863 (2013).

24. J. Gaucher, et al., Distinct metabolic adaptation of liver circadian pathways to acute and chronic patterns of alcohol intake. Proc. Natl. Acad. Sci. U. S. A. 116, 25250–25259 (2019).

25. L. V. M. de Assis, M. Demir, H. Oster, Nonalcoholic steatohepatitis disrupts diurnal liver transcriptome rhythms in mice. Cell. Mol. Gastroenterol. Hepatol. 16, 341–354 (2023).

26. N. Wittenbrink, et al., High-accuracy determination of internal circadian time from a single blood sample. J. Clin. Invest. 128, 3826–3839 (2018).

